# Volumetric multiplexed FISH for molecular profiling of intact mouse vagal ganglia

**DOI:** 10.64898/2026.12.14.774069

**Authors:** Tiago A. Ferreira, Mark Eddison, Yisheng He, Kari Close, Gudrun Ihrke, Yin Liu

## Abstract

Peripheral sensory neurons constitute a major pathway for communication from the body to the central nervous system. Understanding their extensive molecular diversity is fundamental to elucidating their sensory and signaling functions and the organizational principles of peripheral sensory pathways. Existing approaches for molecularly characterizing these neurons rely on dissociated cells or on tissue sections, both of which pose challenges to comprehensive sampling and accurate enumeration of individual neurons within a ganglion. Here, we describe gEASI-FISH, an adaptation of expansion-assisted iterative fluorescence in situ hybridization (EASI-FISH) for volumetric molecular profiling of intact mouse vagal sensory ganglia. Our method addresses the challenge of uneven tissue expansion associated with tissue heterogeneity and the presence of dense connective tissue in peripheral sensory ganglia. This optimized protocol produces uniformly expanded and optically transparent ganglia that can be imaged throughout their full depth, enabling three-dimensional segmentation of neuronal cell bodies. Endogenous RNA is sufficiently preserved by this protocol, allowing sequential rounds of multiplexed transcript detection by hybridization chain reaction (HCR)-based labeling. gEASI-FISH provides a framework for comprehensive molecular characterization of peripheral sensory neurons in their native spatial context and opens opportunities for integrating their molecular identities with anatomical and functional properties.

## Introduction

Sensory neurons residing in peripheral sensory ganglia innervate a variety of tissues and organs throughout the body, including the skin, muscles, and internal organs. They convey information about the external environment and internal physiological states to the central nervous system, giving rise to perception and regulating physiology and behavior^1–3^. Over the past several decades, molecular profiling studies, especially those recent whole-transcriptomic analyses, have revealed extensive molecular diversity among these neurons in different ganglia, including dorsal root, trigeminal, and vagal ganglia^4–10^. Defining the molecular identities of these neurons provides an entry point for further connecting sensory modalities, anatomical connectivities, and physiological and behavioral functions together for different populations of these neurons and uncovering the organizational principles of peripheral sensory pathways.

Transcriptome-wide profiling of peripheral sensory neurons often relies on dissociation of the corresponding ganglia. Tissue dissociation can result in incomplete and potentially biased recovery of neuronal populations, loss of spatial context, and induction of stress-related gene expression^11,12^. Multiplexed fluorescence in situ hybridization (FISH) and, more recently, in situ sequencing technologies circumvent the sampling bias associated with cell dissociation while preserving spatial information and enabling simultaneous assessment of multiple genes at single-cell resolution^13–17^. However, applications of these technologies to peripheral sensory ganglia have largely relied on thin tissue sections. Unlike many brain structures, peripheral sensory ganglia exhibit considerable variability in morphology, and molecularly distinct neuronal populations are often distributed throughout the ganglion^4,5,8,10^. For abundant neuronal populations, sampling a subset of tissue sections may be sufficient to estimate their relative abundance and spatial distribution when precise enumeration is not required. Rare populations, however, are more susceptible to undersampling, potentially leading to inaccurate estimates of their abundance or even failure to detect them. Although complete reconstruction of a ganglion from serial sections is theoretically possible, it requires labor-intensive collection and imaging of consecutive sections with little tolerance for tissue loss or damage. Furthermore, individual neuronal cell bodies often span multiple sections, introducing additional challenges in image registration, reconstruction of individual cells, and accurate enumeration of neuronal populations.

A promising solution to these challenges is to perform volumetric multiplexed FISH on intact sensory ganglia. Whole-brain multiplexed FISH has been achieved by combining optimized hybridization procedures with tissue clearing and volumetric imaging^18^. However, the incompatibility of certain tissue-clearing procedures with subsequent rounds of hybridization limits the multiplexing capacity of these approaches. Expansion-assisted iterative FISH (EASI-FISH)^19^, on the other hand, enables sequential rounds of RNA detection in thick brain sections and has been adapted to other tissues with dimensions comparable to those of peripheral sensory ganglia^20^. Compared with non-expansion-based approaches, EASI-FISH offers several advantages: anchoring endogenous RNA to an expandable hydrogel facilitates RNA retention throughout tissue processing and repeated rounds of hybridization; enzymatic digestion and physical expansion reduce molecular crowding and facilitate probe accessibility; and the optical transparency of expanded tissues enables imaging at greater depths and a better signal to noise ratio.

Given these advantages, we sought to adapt EASI-FISH for molecular profiling of intact mouse vagal sensory ganglia. However, direct application of the previously published EASI-FISH protocol frequently resulted in severe gel curvature following expansion, rendering subsequent rounds of hybridization and volumetric imaging impractical. We hypothesized that the structural heterogeneity of peripheral sensory ganglia, particularly the presence and organization of dense connective tissue surrounding the ganglia and associated nerves, contributed to uneven tissue expansion and consequent gel deformation. To address this challenge, we optimized the tissue processing procedure by incorporating a Liberase pretreatment and modifying the proteinase K digestion step to incorporate an osmotic gradient. The resulting ganglion-adapted expansion method, termed gEASI-FISH, substantially improved the quality of expanded tissue suitable for volumetric imaging. Using this method, we demonstrate full-depth imaging of intact mouse vagal ganglia with light-sheet microscopy, three-dimensional segmentation of neuronal cell bodies, and multiplexed detection of endogenous mRNA across sequential rounds of hybridization using commercially available hybridization chain reaction (HCR) reagents.

## Results

### Optimized tissue expansion of mouse vagal ganglia

When we first applied the previously published EASI-FISH protocol^19^ to the mouse vagal ganglia (Figure 1a), tissue digestion was incomplete, and due to uneven expansion, gels frequently curved or partially curved, precluding them from reliable imaging (Figure 1b, c). Fully curved gels could not be carried forward to FISH steps and imaging. Although some partially curved gels could be rescued by trimming the gel edges outside the ganglia, they remained prone to damage during handling. Because iterative multiplexing depends on every round of labeling and imaging being reliable, these shortcomings rendered multiplexed profiling of these tissues impractical.

**Figure 1.**
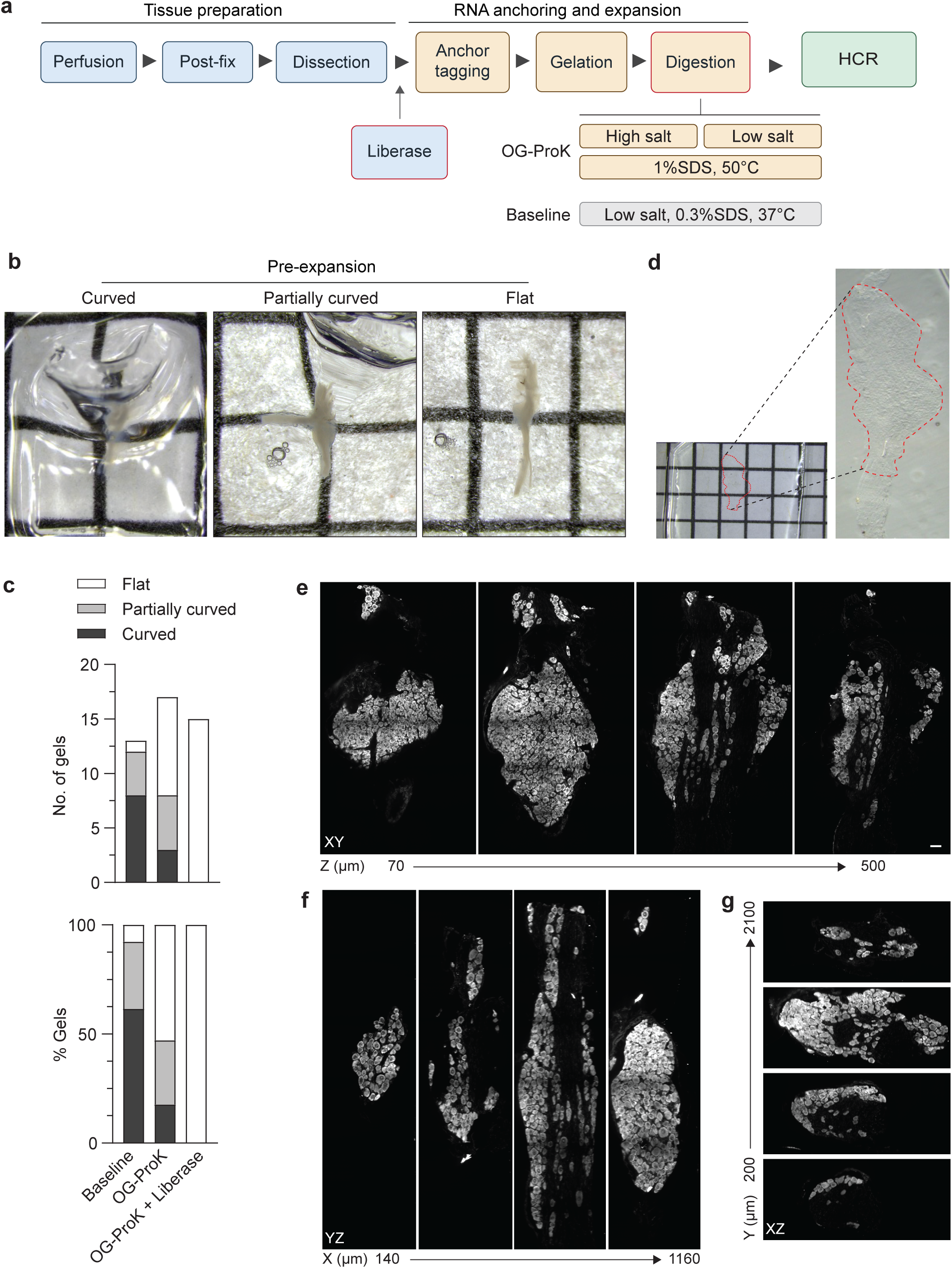
**gEASI-FISH workflow for intact mouse vagal ganglia.**(**a**) Schematic of gEASI-FISH workflow, from tissue preparation through RNA anchoring and expansion to iterative multiplexed HCR rounds. Steps modified relative to standard EASI-FISH (Liberase pretreatment and OG-ProK digestion) are outlined in red. (**b**) Representative images of curved, partially curved, and flat gels during ProK step. Under OG-ProK condition, images were taken before switching to low salt, thus prior to expansion. (**c**) Quantification of gel shape as an indicator of even expansion, shown as number (top) and percentage (bottom) of gels per condition (N = 13, 17 and 15, respectively). (**d**) Representative example of a fully expanded gel at the end of the expansion workflow. Space between grids in b and d is 2.5 mm. **(e-g)** Representative optical sections through the same volume along the XY (e), YZ (f), and XZ (g) planes, taken at multiple positions along the indicated axis, showing consistent signal throughout the ganglion. Scale bar, 100 µm.

To adapt this protocol to the vagal ganglia, we first modified the proteinase K digestion step by increasing both the incubation temperature and the SDS concentration to further digest the tissue. We also reasoned that expanding tissues too quickly before complete digestion could result in sample cracks, deformations, or tearing away from the gel at the tissue-gel interface. Therefore, we introduced an osmotic gradient during proteinase K digestion (OG-ProK; Figure 1a), since salt concentration controls gel expansion and lowering it gradually delays higher expansion factors until the tissue has been sufficiently digested. This high temperature/SDS and OG-ProK modification increased the proportion of flat gels and decreased the proportion of fully curved gels, relative to the baseline protocol (Figure 1c). However, despite this improvement, some gels remained curved, demanding further improvement to achieve consistency.

Sensory ganglia and their nerves are ensheathed by connective tissues. The outer epineurium, which wraps peripheral nerves and is continuous with the connective tissue capsule of their ganglia, consists predominantly of type I collagen, with some type III, arranged in thick, wavy bundles. Beneath it, the perineurium forms a diffusion barrier of concentric layers of flattened perineurial cells connected by tight junctions and surrounded by basement membrane, with collagen fibrils in the interlamellar spaces^21–23^. These features likely hinder reagent penetration and resist the proteinase K digestion on which expansion protocols rely, leading to suboptimal expansion.

To address this issue, we added a pretreatment step with Liberase before gelation (Figure 1a). Liberase is a blend of purified collagenase I and II and thermolysin, and it has previously been reported to loosen rat sciatic nerve fascicles without destroying tissue architecture^24^. Collagen remains accessible to enzymatic digestion after aldehyde-based fixation, and collagenase digestion has previously been incorporated into expansion protocols to enable uniform expansion of collagen-abundant tissue^25^. Adding a Liberase pretreatment before OG-ProK significantly improved the consistency of the protocol and all gels yielded under the combined condition were flat and became sufficiently transparent after completion of the proteinase K digestion step (Figure 1c, d).

### Full-volume imaging of expanded ganglia and cell segmentation

We next examined if the expanded ganglia had enough optical clarity for full-volume imaging by light-sheet microscopy. Expanded gels were treated with DNase, which digests the genomic DNA and allows DAPI to predominantly label RNA in the cells (referred to as cytoDAPI hereafter). This cytoDAPI staining serves both as a cytoplasmic labeling for later cell segmentation and as an indicator for RNA retention. Owing to the even expansion with our optimized protocol, we were able to image entire ganglia across their full-depth by light-sheet microscopy. Optical sections taken at different planes of the volume in each orthogonal plane (XY, YZ, and XZ) show consistent signal throughout the ganglion, with no apparent attenuation with depth (Figure 1e-g).

To quantitatively assess depth-dependent optical attenuation in the expanded ganglion, we segmented all neuronal cell bodies in the ganglion with a memory-efficient chunked workflow and measured the mean cytoDAPI intensity of each segmented cell as a function of imaging depth across the Z-axis (Figure 2a). Neuronal cell bodies were robustly segmented throughout the ganglion volume, as shown by 3D rendering of the segmentation masks and by single-plane views at superficial and deep positions (Figure 2b-d). Mean per-cell cytoDAPI signal intensity declined only modestly with depth (linear fit slope =-0.22 a.u./µm; Spearman r =-0.28, P < 0.0001), corresponding to a ∼20% decrease over 400 µm relative to the fitted surface value (95% CI 17-22%). Cells at the deepest planes (∼370 a.u. at 400 µm) remained well above the local background (∼115-135 a.u.; mean fluorescence of the gaps between segmented cell bodies in the same plane, Figure 2e), with a cell-to-background ratio of ∼3 at all depths. Furthermore, we did not observe compromised segmentation of neuronal cell bodies throughout the sample. Together, these results demonstrate that expanded ganglia can be imaged through their full volume with minimal optical attenuation, enabling reliable cell-level analysis across the entire tissue.

**Figure 2.**
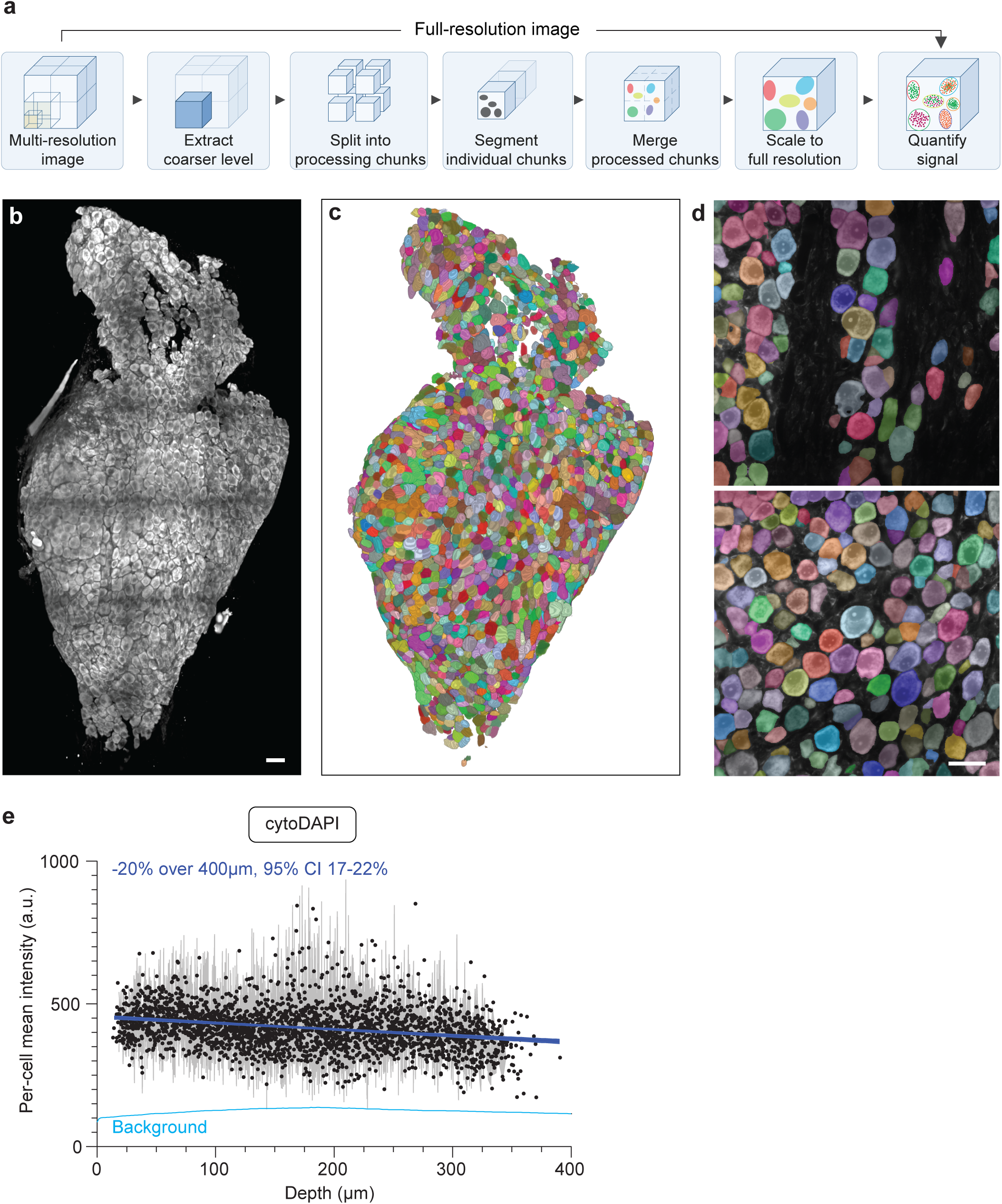
**Neuronal cell body segmentation and signal quantification.**(**a**) Schematic illustrating image analysis pipeline. (**b**) 3D rendering of a whole ganglion labeled with cytoDAPI staining, imaged by light-sheet microscopy. The faint horizontal shades correspond to the overlap regions between stitched fields of view. Scale bar: 100 µm. (**c**) 3D segmentation of all neuronal cell bodies in the ganglion. (d) Zoomed in views of the segmentation overlaid on the cytoDAPI signal. Scale bar: 100µm. (**e**) Mean per-cell cytoDAPI intensity as a function of imaging depth. Black dots show the mean intensities of individual segmented cells and gray bars show the standard deviation across cells at individual plane. The blue line represents a linear fit with a slope corresponding to a ∼20% intensity reduction over 400 µm (95% CI 17–22%). The bottom trace (“Background”) represents the mean fluorescence of the space between segmented cell bodies across the Z-axis.

### Multiplexed detection of endogenous RNA in intact ganglia

We next tested whether mRNA is sufficiently preserved in expanded ganglia to support iterative, multiplexed detection. We used the standard HCR protocol as previously described^19^. As a first test, we probed for *Phox2b*, a marker of placode-derived sensory neurons that forms the nodose ganglion, and *Prdm12*, a marker of neural crest-derived sensory neurons that forms the jugular ganglion^6^. In the mouse vagal ganglia, these two ganglia are fused but still maintain their relative superior and inferior positions. As expected, the complementary expression of these two genes separated the nodose and jugular ganglia in all ganglia examined (Figure 3a). To quantify this, we segmented individual neurons and measured the mean *Prdm12* and *Phox2b* signal intensity in each neuron. *Prdm12* signal was strong, and its distribution across neurons was bimodal, so we used the valley between the two modes as a cutoff to define *Prdm12*^+^ and *Prdm12*^-^ neurons (Figure 3b). *Phox2b* signal was weaker than *Prdm12*, and its distribution was also bimodal, albeit with less clearly separated modes. As expected, *Prdm12*^+^ neurons showed low *Phox2b* intensity. In contrast, *Prdm12*^-^ neurons spanned a wide range of *Phox2b* intensities that overlapped substantially with those of *Prdm12*^+^ neurons (Figure 3c). This overlap prompted us to inspect the original images for neurons expressing low or undetectable levels of both genes. We identified such neurons, with almost no detectable *Phox2b* signal and markedly lower *Prdm12* signal than *Prdm12*^+^ neurons. They were intermingled with *Phox2b*^+^ and *Prdm12*^+^ neurons, mainly on the jugular side of the ganglion (Figure 3d). This population has not been described in previous scRNA-seq studies, possibly because jugular neurons are preferentially lost during dissociation^26^. Because gEASI-FISH preserves the intact ganglion, it retains neurons from both the nodose and jugular regions, allowing such populations to be detected.

**Figure 3.**
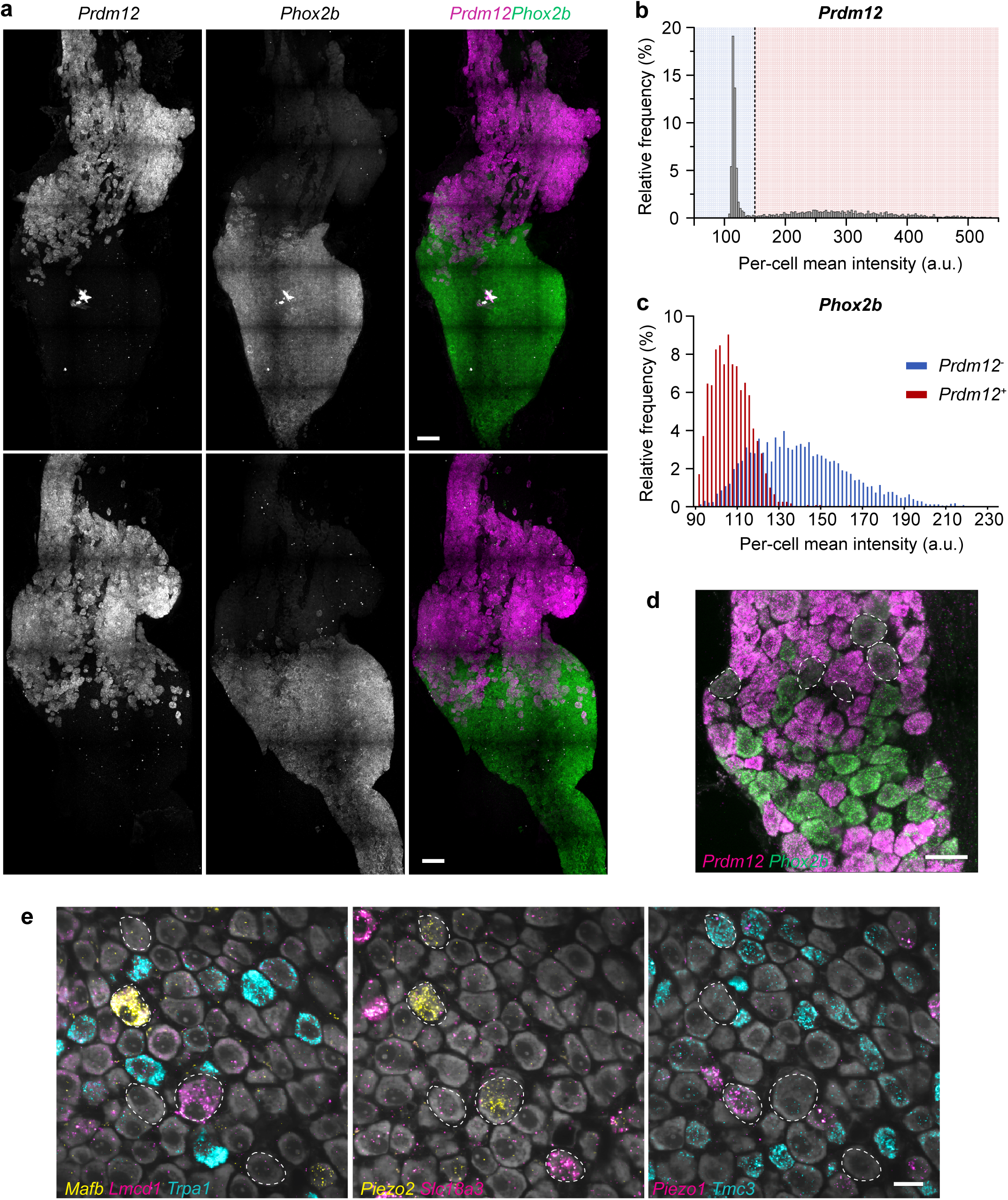
Multiplexed HCR in intact expanded mouse vagal ganglia. (**a**) Maximum intensity projections of two intact ganglia probed for *Prdm12* and *Phox2b*. *Prdm12*, a neural crest marker, and *Phox2b*, a neural placode marker, delineate the jugular and nodose ganglia, respectively. Scale bars, 150 µm. (**b**) *Prdm12* signal distribution (n = 6,091). The dashed line at 150 separates *Prdm12*^-^ (blue shading) from *Prdm12*^+^ (red shading) cells, with the cutoff placed in the valley between the two modes. (**c**) Distribution of *Phox2b* signal from *Prdm12*^+^ (red, n = 2,520) and *Prdm12*^-^ (blue, n = 3,571) cells. Each distribution is normalized to its own total (relative frequency, %). (**d**) Zoomed in image showing *Prdm12*^+^ and *Phox2b*^+^ neurons, and a separate population of neurons with no detectable *Phox2b* signal and markedly lower *Prdm12* signal (circled in dashed lines). Scale bars, 100 µm. (**e**) An example of three rounds of multiplexed HCR on the same ganglion. CytoDAPI staining shown in gray. Dashed outlines mark the same cells across rounds. Scale bar, 50 µm. All dimensions refer to the expanded tissue.

Finally, we probed the expanded ganglia across three sequential rounds with probes detecting 7 endogenous genes: *Piezo1*, *Tmc3*, *Piezo2*, *Slc18a3*, *Trpa1*, *Mafb*, and *Lmcd1* (Figure 3e). These genes were selected due to their robust expression in subpopulation of mouse vagal sensory neurons^6,7,9,10,26^. CytoDAPI staining was included in each round for cross-round image registration and identifying matching cells across multiple rounds. Each probe revealed distinct expression patterns across the entire ganglia as expected. Because the ganglia remained embedded in the gel throughout, its orientation and spatial arrangement were preserved across imaging rounds, so the raw volumes were already in close correspondence without computational registration. This allowed individual neurons to be matched between rounds by visual inspection. Together, these results demonstrate that expanded ganglia retain sufficient mRNA for multiple rounds of FISH, supporting cell-resolved, multiplexed molecular profiling of intact ganglia.

## Discussion

In this study, we developed a sensory ganglion-adapted EASI-FISH method and demonstrated its robustness in yielding consistent tissue expansion for imaging the full-volume of the vagal ganglia, allowing three-dimensional segmentation of individual neuronal cell bodies, and sufficient preservation of endogenous mRNA for multi-round of multiplexed in situ hybridization. By providing volumetric, multiplexed, single-cell-resolution gene expression profiling of intact ganglia, our method fills the gap between dissociation-based transcriptomic profiling, which lose spatial context and may bias cell recovery, and section-based FISH, which risks undersampling and complicates reconstruction of individual cells.

Beyond serving as a stand-alone approach for molecular characterization, gEASI-FISH opens opportunities for integration with orthogonal experimental approaches to link the molecular identities of vagal sensory neurons with their anatomical and functional properties. First, combining gEASI-FISH with retrograde labeling from peripheral organs would enable comprehensive molecular characterization of neurons innervating specific organs, including an unbiased assessment of the number and diversity of molecularly defined populations that supply a given organ. Second, pairing this method with sparse single-neuron labeling and organ tissue clearing would allow the morphology and peripheral terminal structures of individual neurons to be traced and assigned to molecularly defined cell types, directly linking anatomical features with molecular identity. Third, gEASI-FISH could be combined with *in vivo* calcium imaging of the ganglia to register neuronal activity patterns with molecular identity. Post-hoc multiplexed in situ hybridization following *in vivo* imaging has been achieved on sensory ganglia using section-based^10^ or whole-mount approaches^27^. However, section-based approaches require the sectioning plane to be closely aligned with the *in vivo* imaging plane to permit reliable registration and are vulnerable to section loss or damage, whereas non-expansion whole-mount approaches are limited by tissue opacity to only characterizing cells on the ganglion surface. By preserving the ganglion intact and enabling imaging of the full volume, gEASI-FISH would avoid the constraints imposed by sectioning and the depth limitation of conventional whole-mount imaging, allowing functionally characterized neurons to be more reliably and completely mapped onto their molecular identities.

Several avenues exist for further development of gEASI-FISH. First, the optimizations described here, which address the uneven expansion caused by dense connective tissue, may extend the applicability of this method to other peripheral sensory ganglia, including dorsal root, trigeminal, and sympathetic ganglia, as well as to other tissue types ensheathed in or interspersed with dense connective tissue. Second, the multiplexing capacity could be increased by adopting iterative HCR-based strategies such as cycleHCR^28^, a direct extension of the labeling chemistry used here, or, with further development, combinatorial barcoding schemes such as MERFISH and seqFISH+^13,14^, which offer greater encoding efficiency per imaging round but place more stringent demands on transcript resolution and cross-round registration in large volumetric samples. Third, the analysis could be extended beyond neuronal cell bodies to the segmentation and molecular characterization of non-neuronal cells, including satellite glia and immune cells, enabling studies of neuron-glia and neuron-immune interactions in their native spatial context. Finally, the development of an integrated and user-friendly software pipeline for image processing, segmentation, and multi-round registration would lower the barrier to adoption and facilitate broader application of this method. Together, these developments would further establish volumetric molecular profiling of intact ganglia as a platform for dissecting the organization of peripheral sensory pathways.

## Acknowledgements

We thank Paul Tillberg and Valentina Gandin for helpful discussions on the expansion method, and Carsen Stringer for help on using Cellpose. All work was supported by the Howard Hughes Medical Institute through Janelia Research Campus (Y.L., the MultiFISH Project Teams, and Project Technical Resources).

## Author contributions

T.F. and Y.L. conceived the study and wrote the manuscript with input from all authors. T.F. and M.E. designed the experiments. T.F., Y.H. and K.C. performed tissue expansion and HCR. M.E. performed light-sheet imaging. T.F. analyzed the data.

## Methods Animals

Wild-type C57BL/6 animals were obtained from Charles River Laboratories. Adult females (12-15 weeks) were used for all experiments. All animal procedures were performed in accordance with protocols approved by the Institutional Animal Care and Use Committee (IACUC) of the Howard Hughes Medical Institute’s Janelia Research Campus.

## Tissue processing

After perfusion with 4% PFA, the base of skull was collected and post-fixed overnight at 4°C. Ganglia were then dissected in ice-cold PBS with 10 mg/ml polyvinylsulfonic acid (PVSA), a low-cost RNase inhibitor^29^. Ganglia were then treated with Liberase (Roche, cat. no. 05401020001, Liberase™ TL Research Grade) at a final concentration of 2 Wünsch U/mL in PBS containing 0.05% (w/v) CaCl₂ (4.5 mM) for 45 min at 37 °C on a nutator. Single-use Liberase stock aliquots were made in RNase-free PBS at 13 Wünsch U/mL and stored at -20°C. Liberase was chosen because it is a blend of highly purified collagenases I and II, mixed in a precise ratio to each other. It also contains thermolysin, a heat-stable, non-clostridial neutral metalloproteinase that acts synergistically to break down the non-collagen components of the extracellular matrix (ECM).

Subsequent EASI-FISH processing followed the original protocol^19^ with modifications to the gel recipe, RNA anchoring, and proteinase K digestion. Tissue was first permeabilized for 30 min in 20 mM MOPS with 0.5% Triton X-100 and then incubated in 1 mg/mL HPLC purified Melphalan-X^30^ (also in MOPS 0.5% Triton X-100) overnight at 37 °C without agitation to attach gel anchors to RNA and fully permeabilize the sample. Initially, we also included 0.1 mg/mL AcX for protein anchoring in this step but found that omitting it reduced cracking and improved gel handling. After washing the second morning, tissue was placed in the center of a gelation chamber (silicone gasket) and then equilibrated with gelation solution of a medium-density gel^20^, containing acrylamide monomer, bis(acryloyl)cystamine crosslinker, and APS/TEMED, for 30 min on ice. The gelation solution also contained 4-hydroxy-TEMPO, a polymerization inhibitor that slows onset of gelation and allows the solution to diffuse throughout the tissue. After equilibration, the chamber was filled with fresh gelation solution, enclosed by a coverslip, and the gel was polymerized at 37°C for 2 h. After polymerization, the gel was removed from the chamber, trimmed with a razor blade, and processed for proteinase K digestion.

We tested two proteinase K digestion conditions. In the baseline condition, gels were incubated overnight at 37 °C in 0.3% (w/v) SDS, 50 mM NaCl, 50 mM Tris-HCl, 1 mM EDTA, and 0.5% (v/v) Triton X-100. In the OG-ProK condition, samples were incubated at 50 °C in 1% (w/v) SDS, 50 mM Tris-HCl, 1 mM EDTA, and 0.5% (v/v) Triton X-100 with a stepwise NaCl gradient: 500 mM for 8 h, 250 mM overnight, and 100 mM for 24-48 h. Proteinase K (NEB, P8107S) was used at 1:100. A subset of samples pretreated with Liberase were first pre-equilibrated with 500 mM buffer without proteinase K for 1h to allow for buffer equilibration. Digestion then proceeded in a simplified two-step gradient: 500 mM NaCl with proteinase K at 1:100 for 24 h (refresh after overnight) followed by 50 mM NaCl with proteinase K at 1:50 for 24 h (refresh after overnight).

### Probe hybridization and HCR amplification

Probing and amplification proceeded as previously described^19^ but using the improved “HCR-Gold” reagents (Molecular Instruments). In brief, gels were pre-equilibrated in HiFi Probe Hybridization Buffer and then incubated overnight at 37 °C in HiFi Probe Hybridization Buffer containing oligo probes at a final concentration of 10 nM per probe set. Unbound probes were then washed thoroughly in HiFi Probe Wash Buffer and PBS at 37 °C, followed by a final overnight wash in PBS at room temperature.

Probes were detected by the hybridization chain reaction (HCR). Gels were equilibrated in Amplification Buffer for at least 30 min at room temperature. Fluorophore-labeled hairpins h1 and h2 were snap-cooled separately by heating (95 °C for 90 s) and then cooled to room temperature for 30 min. Hairpin pairs were then diluted 1:50 each in 300 µl Gold Amplification Buffer per gel. Gels were incubated in this hairpin solution for 3 h at room temperature, protected from light. Excess hairpins were washed out with Gold Amplification wash buffer and followed by washes in 0.5× SSCT at room temperature. Probe sets, hairpins, and all other HCR reagents were obtained from Molecular Instruments. For multiplexing, hairpins and probes were stripped by DNase I treatment (24 h, 37°C), and the hybridization and amplification steps were repeated with new probe sets.

### Imaging

Gels were left in PBS with 5 µg/ml DAPI overnight at 4°C and imaged on a Zeiss Lightsheet Z.1 microscope using a 20×/1.0 NA water objective. Gels were adhered to a sample mounting holder using poly-L-lysine, the imaging chamber was filled with PBS, left to equilibrate for at least 30 min, and multiple fields of view were collected to tile the whole ganglion using 8% overlap between tiles. Images were acquired at 0.24×0.24×0.42 µm/voxel. Individual tiles were stitched using the cytoDAPI signal (Imaris 11.1, Oxford Instruments), and the final volume was stored as a multi-resolution HDF5 (IMS) file.

### Image processing

The full-resolution volumes were too large to process in one piece, so we identified the cells with a chunk-by-chunk pipeline. A lower-resolution copy (2x down-sampled) of each volume was converted to OME-ZARR^31^ and divided into smaller chunks using patchworks (https://github.com/imcf/patchworks). Each was segmented with Cellpose-SAM (v4.2.1)^32^.

Segmentation details are as follows: model cpsam, 3D mode on GPU; expected cell diameter 43 voxels of the downsampled volume; z-to-xy anisotropy derived from the voxel size of the image; intensities in every chunk rescaled to a single volume-wide range (1^st^–99.5^th^ percentile), with Cellpose’s own per-chunk normalization turned off; chunk size selected automatically by the Patchworks Cellpose planner to contain the full z-stack, with an overlap of 73 voxels between neighboring chunks; empty chunks skipped; within each chunk, before the overlap was trimmed, objects smaller than 15% of the size of a cell of the expected diameter were merged into the neighboring object they touched most, or removed if they touched none, to correct the over-segmentation of cells; 3D flow smoothing was active and the remaining Cellpose parameters were left at their defaults. The chunks were then merged, the resulting cell masks were scaled up to full resolution, and the mean intensity inside each mask was measured using MorphoLibJ^33^ along with the mask volume and size. Background fluorescence in each Z-plane (Figure 2e) was defined as the mean intensity of all pixels outside every mask but inside the 2D perimeter of the ganglion. The perimeter was obtained by manually thresholding the maximum intensity projection of a lower-resolution level and scaling the resulting region of interest up to full resolution. Quantification of *Phox2b* and *Prdm12* signals (Figure 3) was carried out in a similar way. Extracellular background was defined as above, and the cutoff between the two modes of the *Prdm12* distribution was validated by visual inspection. Note that mean intensities underestimate transcript detection as it captures both puncta and their edges, and peak puncta intensities are higher. Segmentation was run on a single workstation (Intel Xeon w7-3465X, 28 cores/56 threads, 1 TB RAM; NVIDIA RTX A6000 GPU, 48 GB VRAM).

## Notes

### Competing Interest Statement

The authors have declared no competing interest.

